# Immune-related lncRNAs in Glioblastoma Patient Myeloid Cells

**DOI:** 10.64898/2026.12.10.770911

**Authors:** Janasha Goffigan-Holmes, Emily Westemeier-Rice, Pierre Manuel Bita Ongolo, Angela Sarmiento, Anthony Nwankwo, Victoria Sanchez, John Lynes, Hannah Sur, Xiang Wang, Gifty Agyemang, Arnold Obungu, Nancy Edwards, Kwadwo Sarpong, Oluwatobi Ariyo, Kory Johnson, Edjah K Nduom

## Abstract

Glioblastoma (GBM) is the most common primary brain tumor in adults, with a median survival of only 14.6 months with standard treatment. Checkpoint inhibition immunotherapy has gained considerable attention over the last decade due to recent success in a variety of cancers; however, these results have not translated to GBM. Long non-coding RNAs (lncRNAs) may represent novel therapeutic targets due to their roles in cancer and immune regulation. In this study, RNA was isolated from peripheral blood myeloid cells from healthy donors (n = 3) and GBM patients (n = 3) and analyzed using a lncRNA microarray. After annotation-based filtering, 124 nonredundant lncRNA probe records were retained, including 11 unique candidates with significant immune-pathway associations in GBM. Cross-referencing with publicly available GBM datasets identified lncRNAs associated with differential tumor expression, immune pathways, patient survival, and expression in GBM infiltrating immune cells. miR22HG emerged as a leading candidate based on its association with immune pathways and survival and its detectable expression in GBM-associated macrophages. Knockdown of miR22HG in primary CD14⁺ cells from healthy donors (n = 3) altered selected transcripts and myeloid cell-surface phenotypes.

## INTRODUCTION

Glioblastoma (GBM) is the most common primary brain tumor in adults. Patients with this malignancy have a median survival of only 14.6 months with standard treatment of maximal surgical resection, chemotherapy, and radiotherapy ^1^. These treatments affect median survival, but epidemiological data show no significant improvement in survival for glioblastoma patients over the last several years ^2^.

With extensive research documenting GBM’s effects on the immune system, immunotherapy has sparked interest among many researchers aiming to improve current treatment modalities ^3^. Immunotherapy is a therapeutic approach that harnesses a patient’s immune system to combat malignancies ^4^. For solid tumors, most progress has been made with checkpoint inhibitors. These antibodies target checkpoint proteins to disinhibit immune cells, allowing them to attack tumors more effectively. Checkpoint inhibition using protein-targeting antibodies has shown efficacy in multiple cancers like melanoma, lymphomas, and non-small cell lung carcinoma ^5,6^. However, these results have not been replicated in GBM ^7–9^. Accordingly, we may need a different approach to effectively treat GBM with immune therapy. We believe that long non-coding RNAs (lncRNAs) could provide the novel approach that is needed for GBM treatment. lncRNAs are non-coding RNA transcripts longer than 200 nucleotides that do not contain open reading frames ^10^. These RNA transcripts were previously thought of as “junk” RNA; however, recent studies have shown they play crucial roles in the maintenance of cellular function ^11^. More importantly, these lncRNAs have been linked to the pathogenesis of over 200 diseases, including Alzheimer’s disease and type 2 diabetes ^12–16^. Multiple cancers, like acute myeloid leukemia, glioma, lung cancer, prostate cancer, hepatocellular carcinoma, breast cancer, cervical cancer, colorectal cancer, and esophageal cancer, have also shown aberrant expression of lncRNAs ^17–23^. In addition to their role in the pathogenesis of non-communicable diseases, their role in immune cell function is also evident. Studies have shown that cytokine-induced Toll-like receptor activation can alter lncRNA expression in immune cells ^24^. lncRNAs can also influence myeloid cell development and differentiation and alter proinflammatory phenotypes in other immune cells ^25^. Because these lncRNAs are involved in a plethora of cancers and in the basic function of the immune system, more research may illuminate novel immunotherapy treatment options using these RNA transcripts. However, no research has yet bridged the gap to target lncRNAs that could have a specific role in immune suppression in GBM patients.

Our current work has sought to compare lncRNA expression in peripheral myeloid cells from healthy donors and patients with GBM. In a subset group, we demonstrate potential differentially expressed lncRNA transcripts between the two groups, and lncRNA expression is distinct enough to separate GBM myeloid cells from healthy donors. A subset of these differentially regulated lncRNAs may have clinical relevance in GBM patients, due to their immune-related protein targets.

## MATERIAL AND METHODS

### Sample Preparation

Peripheral blood mononuclear cells (PBMCs) from normal donors (n = 3) and patients with glioblastoma (n = 3) were thawed and washed in 8mL of Lonza X-VIVO medium (Bioscience) supplemented with 100uL of DNase to prevent cellular aggregation (Genentech). Cell counts were performed upon thaw with the Nexcelom Cellometer (Bioscience). For magnetic bead separation, PBMCs were resuspended in 80uL of bovine serum albumin (BSA) buffer per 10⁷ cells, prepared by diluting BSA Stock Solution (Miltenyi Biotec, #130-091-376) 1:20 in autoMACS Rinsing Solution (Miltenyi Biotec, #130-091-222). CD14 MicroBeads (20uL per 10⁷ cells; Miltenyi Biotec) were added, and cells were incubated at 4°C for 15 minutes. Following incubation, cells were washed with BSA buffer and resuspended in 500uL of the same buffer.

Cell suspensions were applied to MS columns (Miltenyi Biotec, #130-042-201) positioned on a magnetic separator. Columns were washed three times with 500uL of BSA buffer before removal from the magnetic separator and elution of the retained CD14+ cells. To assess isolation purity, a 10uL aliquot was stained with anti-human CD14-PE (clone REA599) and anti-human CD3-FITC (clone REA613; Miltenyi Biotec), followed by flow cytometric analysis. The remaining CD14+ cells were washed and resuspended in TRIzol reagent (500uL per 2 × 10⁷ cells; Thermo Fisher Scientific, #15596026) and stored at -80°C until further processing.

### Microarray Processing and Differential Expression Analysis

Samples were submitted to Arraystar (Human V5.0 LncRNA Array Service #AS-S-LNC-H, Rockville, MD) for lncRNA microarray profiling using a platform containing 59,125 probes. Expression data were quantile-normalized and evaluated using covariance-based principal component analysis (COV-PCA). Signal-dependent noise filtering was performed using locally weighted scatterplot smoothing (LOWESS; cutoff = 5). Differential expression between healthy-donor and GBM derived CD14+ monocytes was assessed using Welch-modified t-tests, with an uncorrected P-value < 0.05 and an absolute linear fold change ≥ 1.5 as selection criteria. Benjamini–Hochberg correction was applied to assess multiple-testing-adjusted significance. Candidate probes were further filtered using Arraystar Gold Standard reliability and long-noncoding RNA annotations, with a minimum transcript length of 200 nucleotides. Redundant records were removed based on identical probe identifiers, sequence names, gene symbols, probe sequences, and associated gene names.

### Identification of Immune-Related Pathway Associations

The GBM subset of the ImmLnc *Lnc_Pathways_Sig* dataset was downloaded. Candidate lncRNA identifiers from the filtered microarray dataset were mapped to Ensembl (Release 2026-07) gene identifiers and cross-referenced with the GBM-specific ImmLnc entries. The downloaded dataset contained lncRNA pathway associations preselected by ImmLnc using an absolute lncRNA regulatory enrichment score (|lncRES|) > 0.995 and a false discovery rate (FDR) < 0.05. The lncRES metric incorporates enrichment direction and statistical significance, whereas the separately reported enrichment score (ES) represents the signed pathway enrichment statistic. Reported ES values were used to generate the heatmap, with a diverging color scale centered at zero. lncRNA-pathway combinations without reported significant associations were represented as missing values. Genomically associated protein-coding genes and their corresponding relationship classifications were obtained from Arraystar microarray annotations. Associations meeting the FDR-adjusted p-value threshold < 0.05 were retained.

### Gene Expression and Overall Survival Analysis

Expression of candidate lncRNAs and their genomically associated protein-coding genes was evaluated using Gene Expression Profiling Interactive Analysis (GEPIA)^26^. Individual genes were analyzed using the Expression DIY Boxplot module, with GBM selected as the tumor dataset. The analysis was performed using an absolute log₂ fold-change cutoff of 0.585, a p-value cutoff of 0.05, and a jitter size of 0.4. Tumor expression data from The Cancer Genome Atlas (TCGA-GBM) were compared with normal brain expression data from TCGA and the Genotype-Tissue Expression (GTEx) project. Gene expression boxplots were generated individually using the same settings.

Overall survival associations were evaluated using the GEPIA Survival Analysis module and TCGA-GBM data. Candidate lncRNAs and their associated protein-coding genes were analyzed individually, with patients stratified into high- and low-expression groups using a median expression cutoff. Kaplan–Meier survival curves were generated, and survival differences were assessed using the log-rank (Mantel–Cox) test. Hazard ratios (HR) were estimated using the Cox proportional hazards model. A nominal P-value < 0.05 was used to identify exploratory survival associations, and no adjustment for multiple comparisons was performed.

### Single-Cell Gene Expression Analysis

Single-cell expression of candidate lncRNAs and associated protein-coding genes was examined using publicly available datasets from the Broad Institute Single Cell Portal ^27,28^. The adult and pediatric GBM dataset SCP393, An Integrative Model of Cellular States, Plasticity, and Genetics for Glioblastoma, was accessed to evaluate expression across the study-defined macrophage, malignant, oligodendrocyte, and T-cell populations.^29^ Genes were queried using recognized gene symbols, and expression was displayed using the Single Cell Portal dot-plot visualization. Dot size represented the percentage of cells with detectable transcript expression, while color represented scaled mean expression within each gene.

### Functional Enrichment Analysis

Protein association network analysis was performed using STRING with Homo sapiens as the reference organism.^30^ Protein-coding genes associated with prioritized candidate lncRNAs were evaluated independently using the STRING single-protein search function. Genes were selected for analysis when evidence was present for both the candidate lncRNA and its associated protein-coding gene across at least two downstream analysis categories. The full STRING functional association network was selected, with a required interaction score of 0.700, a maximum of 10 first-shell interactors, and no second-shell interactors. Gene Ontology (GO) Biological Process enrichment analysis was performed for each protein association network. Enrichment significance was assessed using Benjamini-Hochberg FDR correction, with an adjusted p-value < 0.05. Biological processes were grouped using an annotation similarity threshold of 0.8 and ranked by STRING signal. The 10 highest-ranked terms were visualized using enrichment strength as the horizontal axis, the number of annotated network proteins as dot size, and FDR as dot color. Enriched biological processes were subsequently summarized for each protein association network.

### lncRNA knockdown in healthy myeloid cells

Additional PBMCs from normal donors (n = 3) were obtained and processed as stated above. An aliquot of 3·10^6^ freshly isolated CD14+ cells were used for electroporation with the Neon™ NxT Transfection System (Thermo Fisher Scientific, Massachusetts, USA). The cells were washed with DPBS-/- and pelleted by centrifugation at 400 × g for 5min at RT. The cell pellet was resuspended in Resuspension R buffer at a final density of 5.3·10^6^ cells/mL. The amount of 50uM siRNA used equaled to 10% of the total volume of resuspension R buffer. Electroporation was performed in the “E” electroporation buffer using a 10 µL Neon tip with one pulse set to a voltage of 1700V and a 20 ms pulse width. Subsequently, cells were transferred to pre-warmed 24-well plates containing 500 uL /well of media (RPMI with 10% FBS). Knockdown efficiency was assessed after 24 h by RT-qPCR. The sequence used for miR22HG-siRNAs was adopted from Deng et al. (2021) ^31^. Duplex siRNA against miR22HG and Dsi Control were purchased from Integrated DNA Technologies, Inc. (Coralville, IA). Sequences are reported in Supplemental Table S1.

### RT-qPCR

Total RNA was extracted using TRIzol® reagent (Invitrogen, Carlsbad, CA, USA). Total RNA was eluted in 25 µl of RNase- and DNase-free water. RNA concentrations were determined with a NanoDrop One Spectrophotometer (Thermo Fisher Scientific). For first-strand cDNA synthesis, 500 ng of total RNA was reverse transcribed using iScript Reverse Transcription Supermix (Bio-Rad, California, USA). qPCR was run on the QuantStudio 5 Real-Time PCR Instrument (Applied Biosystems, California, USA) with RPL13A as an internal control. The primers used in this study are reported in Supplemental Table S1. The 2^−ΔΔCt^ method was employed to analyze the mRNA expression levels.

### Flow Cytometry

An aliquot of 2.5-3·10^6^ CD14^+^ electroporated cells was resuspended in 100 µl of FACS buffer (DPBS supplemented with 0.5% BSA and 0.1% sodium azide) and added to polystyrene round-bottom 12×75 mm BD Falcon tubes (#352052). Fc receptor block was diluted 2:100 in FACS buffer, and 100 µL was added to the suspended cells. Cells were incubated on ice for 20 min, then centrifuged at 1500rpm for 5min at 4°C. Cells were washed 3x in FACS buffer and incubated on ice for 1hr prior to staining. The antibodies used for staining are reported in Supplemental Table S1. Cells were washed 3x in FACS buffer followed by live/dead staining at RT for 20min (Zombie NIR diluted 1:10,000; BioLegend). Cells were washed 2x in FACS buffer, then fixed for 20min in 4% PFA on ice. Cells were washed 2x in FACS buffer, then resuspended as a single-cell suspension in FACS buffer for flow cytometry (Cytek Aurora 5L).

### ELISA

Conditioned media from si-negative control and si-miR22HG treated CD14⁺ cells were analyzed for soluble CCL18, CD206, IL10 and TNFα using the Human PARC/CCL18 ELISA Kit (Invitrogen, Cat. No. EHCCL18), Human MMR/CD206 ELISA Kit (Invitrogen, Cat. No. EH329RB), Human IL10 Instant ELISA kit (Invitrogen, Cat. No. BMS215INST), and Human TNFα High sensitivity ELISA Kit (Invitrogen Cat. No. BMS223-2HS) respectively. Both assays were performed according to the manufacturer’s instructions. Briefly, standards and samples were added to antibody-coated microplates and incubated to allow target antigen binding. Plates were washed and sequentially incubated with the corresponding biotinylated detection antibody and streptavidin-HRP, with washing between steps. TMB substrate was added for color development, followed by stop solution. Absorbance was measured at 450 nm, and CCL18, soluble CD206, IL-10, and TNFα concentrations were determined from the respective standard curves.

## RESULTS

### Identification of Differentially Expressed lncRNAs in Peripheral Blood Monocytes of Normal Donors and GBM Patients

Expression profiles of lncRNA transcripts from peripheral blood CD14+ monocytes of healthy donors (n = 3) and patients with glioblastoma (n = 3) were obtained from Arraystar and subjected to normalization and quality-control analysis. Following quantile normalization, expression distributions were comparable across all six samples (Supplemental Figure S1A–B). Covariance-based principal component analysis (COV-PCA) was performed to evaluate sample variability before and after noise filtering (Supplemental Figure S1C–D). A signal-dependent noise model using locally weighted scatterplot smoothing (LOWESS), with an expression cutoff of 5, retained 47,223 of the original 59,125 microarray probes for differential-expression analysis (Supplemental Figure S1E).

Welch-modified t-testing identified 1,706 probes meeting an uncorrected p-value threshold of <0.05 and an absolute linear fold-change magnitude of ≥1.5. Annotation-based filtering was subsequently performed to enrich for high-confidence lncRNA transcripts (Figure 1). Of these, 1,267 probes were excluded based on their Gold Standard annotation status. An additional 49 probes were excluded based on transcript-type classifications other than long noncoding RNA. Following verification of RNA classification and transcript length (≥200 nucleotides), 266 redundant records were removed based on identical probe identifiers, chromosomal annotations, gene symbols, sequences, and associated gene names. This filtering process yielded 124 nonredundant Gold Standard lncRNA probe records for subsequent analyses (Figure 1 A). Of the unique probes, 49 correlated with unique candidate lncRNAs differentially expressed between GBM Patient PBMCs and healthy donor PBMCs (Figure 1B).

**Figure 1.**
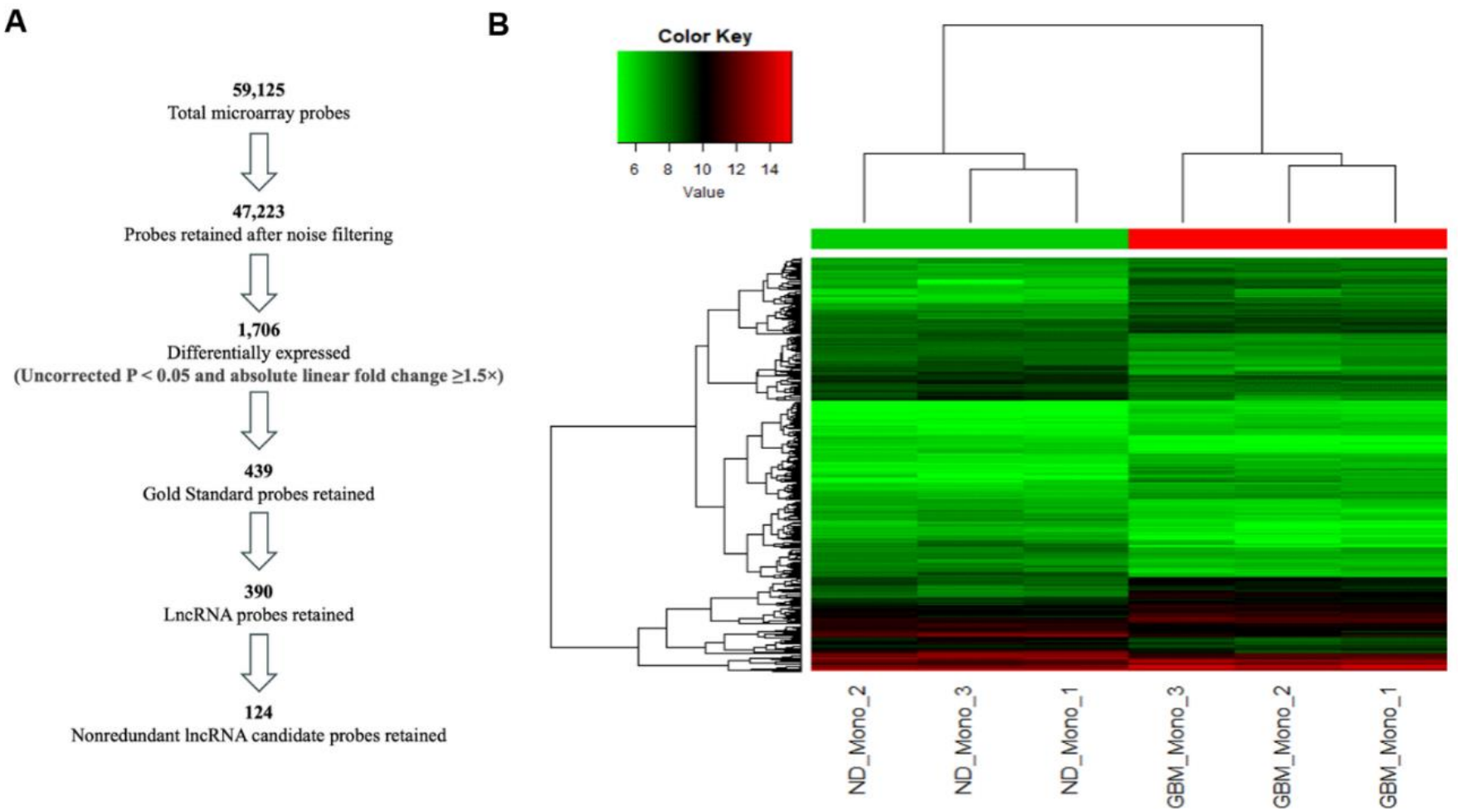
Significant lncRNAs identified via microarray. A. Flowchart of microarray data filtering. B. Heatmap of differentially expressed genes separated by healthy donor and GBM Patient RNA.

### Differential Expression of Candidate lncRNAs and Associated Protein-Coding Genes in GBM Tissue

To determine whether candidate lncRNAs and their genomically associated protein-coding genes exhibited altered expression in GBM tissue, expression was evaluated using the Gene Expression Profiling Interactive Analysis (GEPIA) platform. Expression profiles from TCGA-GBM tumor samples were compared with normal brain tissue data from TCGA and GTEx. For lncRNA-gene pairs represented in the analysis, the direction of differential expression was examined to determine whether changes were concordant (Figure 2), with both transcripts altered in the same direction, or discordant (Figure 3), with the lncRNA and associated gene altered in opposite directions.

**Figure 2.**
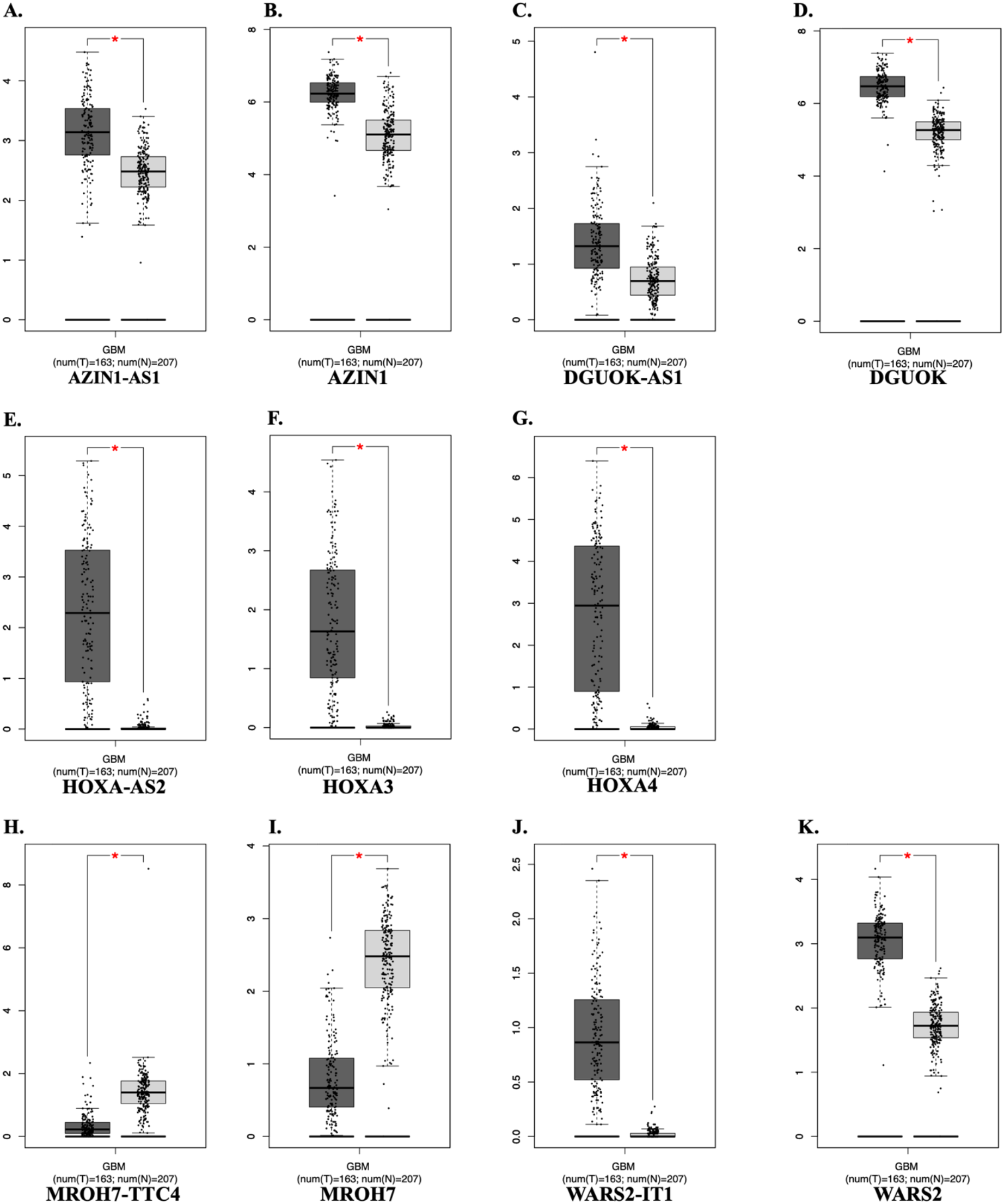
Selected lncRNA–associated gene pairs show concordant expression changes in GBM compared with normal brain. GEPIA expression boxplots are shown for (A–B) AZIN1-AS1 and its genomically associated gene AZIN1, (C–D) DGUOK-AS1 and DGUOK, (E–G) HOXA-AS2 and the associated genes HOXA3 and HOXA4, (H–I) MROH7-TTC4 and MROH7, and (J–K) WARS2-IT1 and WARS2. Expression was compared between TCGA-GBM tumor specimens and TCGA/GTEx normal brain samples and is displayed as log₂(TPM + 1), where TPM represents transcripts per million. The GEPIA display thresholds were |log₂ fold change| ≥ 0.585 and P < 0.05, with jitter size 0.4. Tumor and normal distributions are shown in dark gray and light gray, respectively.

**Figure 3.**
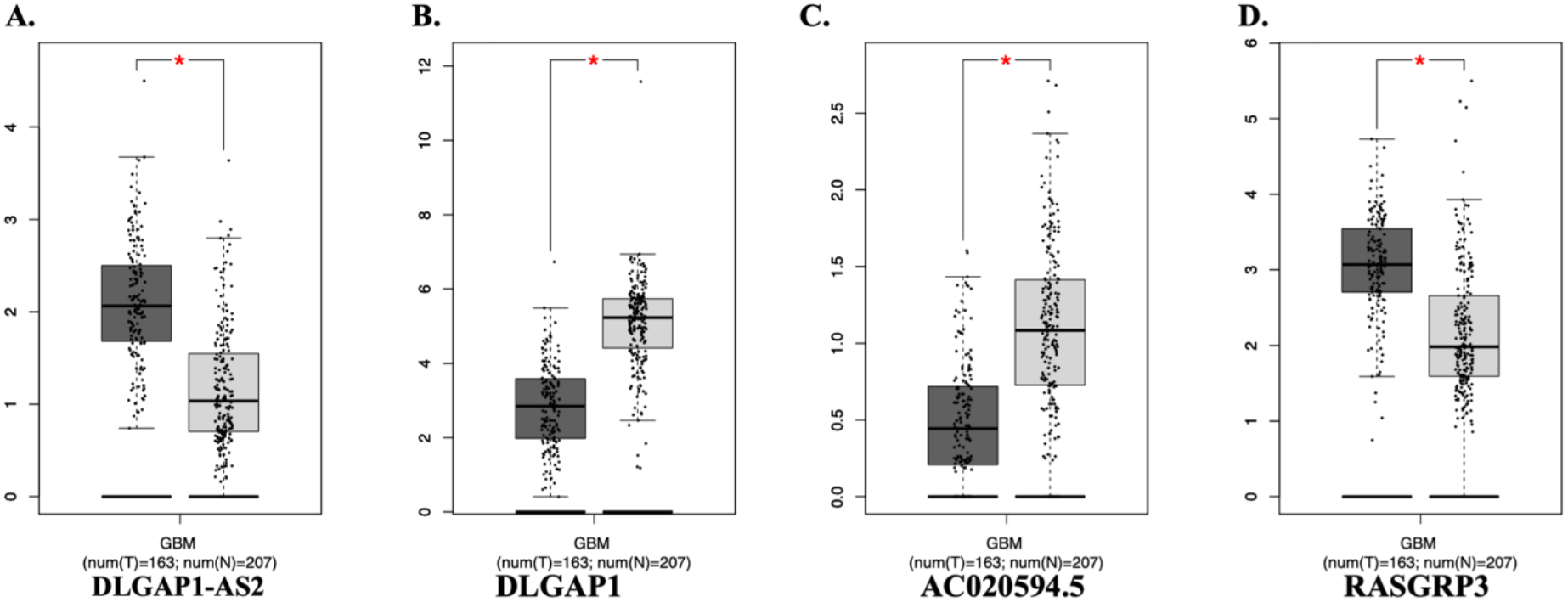
Selected lncRNA–associated gene pairs show discordant expression changes in GBM compared with normal brain. GEPIA expression boxplots are shown for (A–B) DLGAP1-AS2 and its genomically associated gene DLGAP1 and (C–D) AC020594.5 and its genomically associated gene RASGRP3. Expression was compared between TCGA-GBM tumor specimens and TCGA/GTEx normal brain samples and is displayed as log₂(TPM + 1), where TPM represents transcripts per million. The GEPIA display thresholds were |log₂ fold change| ≥ 0.585 and P < 0.05, with jitter size 0.4. Tumor and normal distributions are shown in dark gray and light gray, respectively.

### Association of Differentially Expressed lncRNAs with Immune-Related Pathways in GBM

To investigate the potential immune relevance of the identified lncRNAs, the GBM subset of the Lnc_Pathways_Sig dataset was obtained from the ImmLnc database. Ensembl gene identifiers were identified for 123 of the 124 candidate probe records and cross-referenced with the ImmLnc GBM dataset. This analysis identified 11 unique lncRNAs significantly associated with six immune-related pathways, including antigen processing and presentation, antimicrobials, chemokine receptors, cytokine receptors, cytokines, and natural killer cell cytotoxicity (Supplemental Table S2).

A heatmap was generated using the ImmLnc enrichment scores (ES) to visualize the direction and magnitude of the identified associations (Figure 4). The 11 lncRNAs exhibited 21 significant lncRNA – pathway associations (adjusted P < 0.05), of which 19 demonstrated positive enrichment scores ranging from approximately 0.386 to 0.685. Notably, LINC00852 and RP11-284F21.7 exhibited negative enrichment associations with antigen processing and presentation (ES = -0.533 and -0.5, respectively). Complete enrichment scores and adjusted P-values are provided in Supplemental Table S2. Further examination of the Arraystar microarray annotations identified five candidate lncRNAs with genomic relationships to six protein-coding genes. These relationships included bidirectional, sense-overlapping, and antisense classifications (Supplemental Table S3).

**Figure 4.**
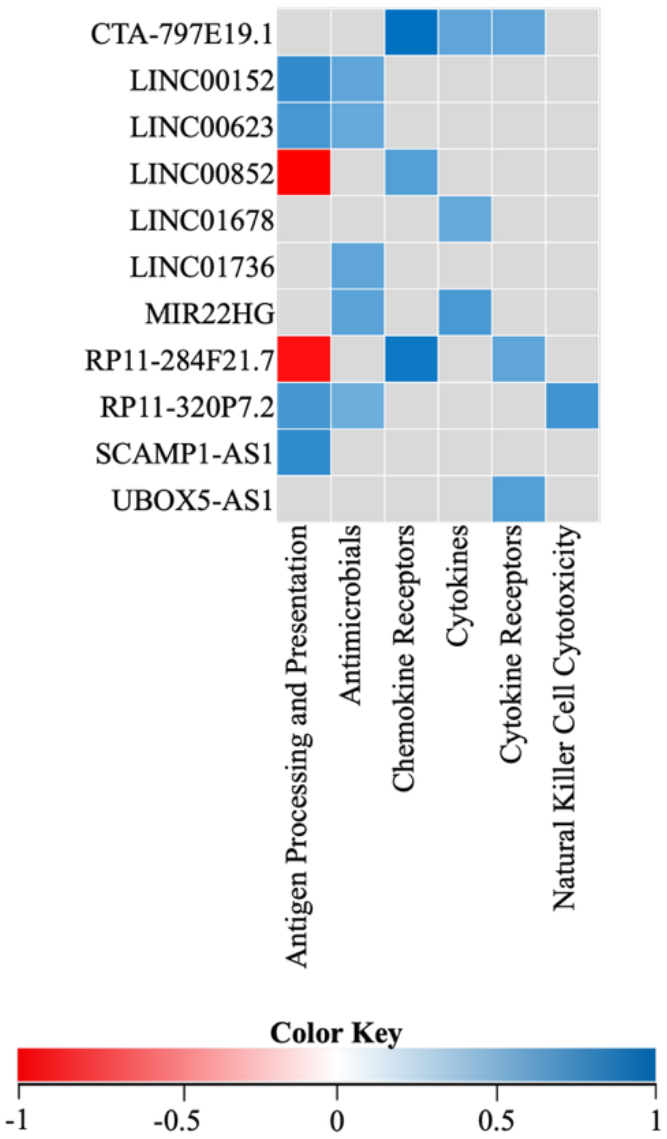
Immune-pathway enrichment associations of candidate lncRNAs in GBM. Enrichment-score (ES) heatmap of 11 candidate lncRNAs (rows) and six immune-related pathway categories (columns), derived from the GBM subset of the ImmLnc Lnc_Pathways_Sig dataset. Red indicates negative ES and blue indicates positive ES (−1 to +1); gray indicates a combination not reported as significant in the dataset. Displayed associations met adjusted p < 0.05. Individual ES values and adjusted p-values are provided in Supplemental Table S4.

To determine if the identified immune-related lncRNAs were differentially expressed in GBM samples, we returned to our previous analysis of the GEPIA database, wherein we discovered many of the lncRNAs also had increased expression in GBM samples. However, not all were significantly higher in the tumor samples. MIR22HG trended higher in tumor samples, but was not statistically significant, while its associated coding gene WDR81 was significantly increased. (Figure 5).

**Figure 5.**
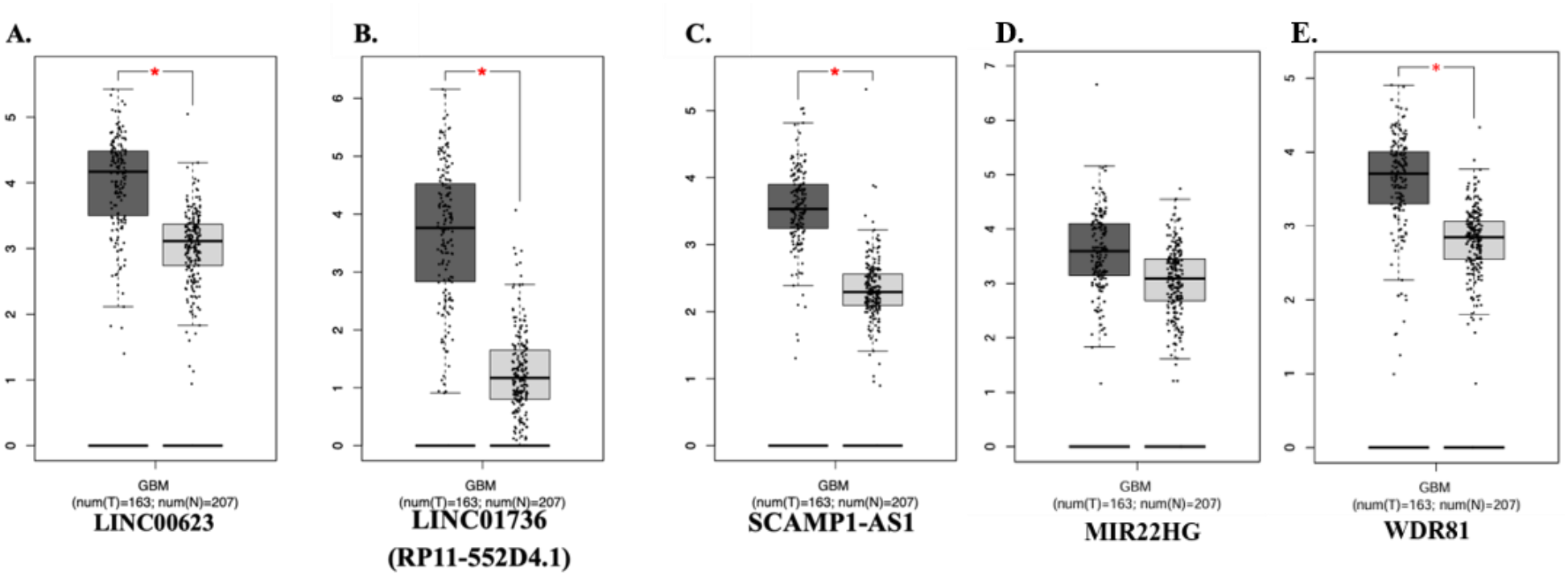
Immune pathway-associated lncRNAs exhibit altered expression in GBM compared with normal brain. GEPIA expression boxplots are shown for (A) LINC00623, (B) LINC01736 (RP11-552D4.1), (C) SCAMP1-AS1 (D-E) MIR22HG and its associated protein WDR81. Expression was compared between TCGA-GBM tumor specimens and TCGA/GTEx normal brain samples and is displayed as log₂(TPM + 1), where TPM represents transcripts per million. The GEPIA display thresholds were |log₂ fold change| ≥ 0.585 and P < 0.05, with jitter size 0.4. Tumor and normal distributions are shown in dark gray and light gray, respectively.

### Correlation of Candidate lncRNAs and their Associated Gene with Overall Patient Survival

To evaluate the potential clinical relevance of the identified candidate lncRNAs and their genomically associated protein-coding genes, overall survival was examined using GEPIA and TCGA-GBM patient data. Kaplan–Meier survival analysis was performed by stratifying patients into high- and low-expression groups based on tumor lncRNA expression (Supplemental Table S4). Five candidate lncRNAs demonstrated nominally significant associations with overall survival in GBM (Figure 6A–E). Higher expression of CTD-2035E11.3, LINC00482, and MIR22HG was associated with increased mortality, whereas higher expression of HCG18 and MIR325HG was associated with reduced mortality. Three genomically associated protein-coding genes also demonstrated nominally significant survival associations. Higher expression of MROH7, RBKS, and RUNX1 was associated with increased mortality (Figure 6F–H).

**Figure 6.**
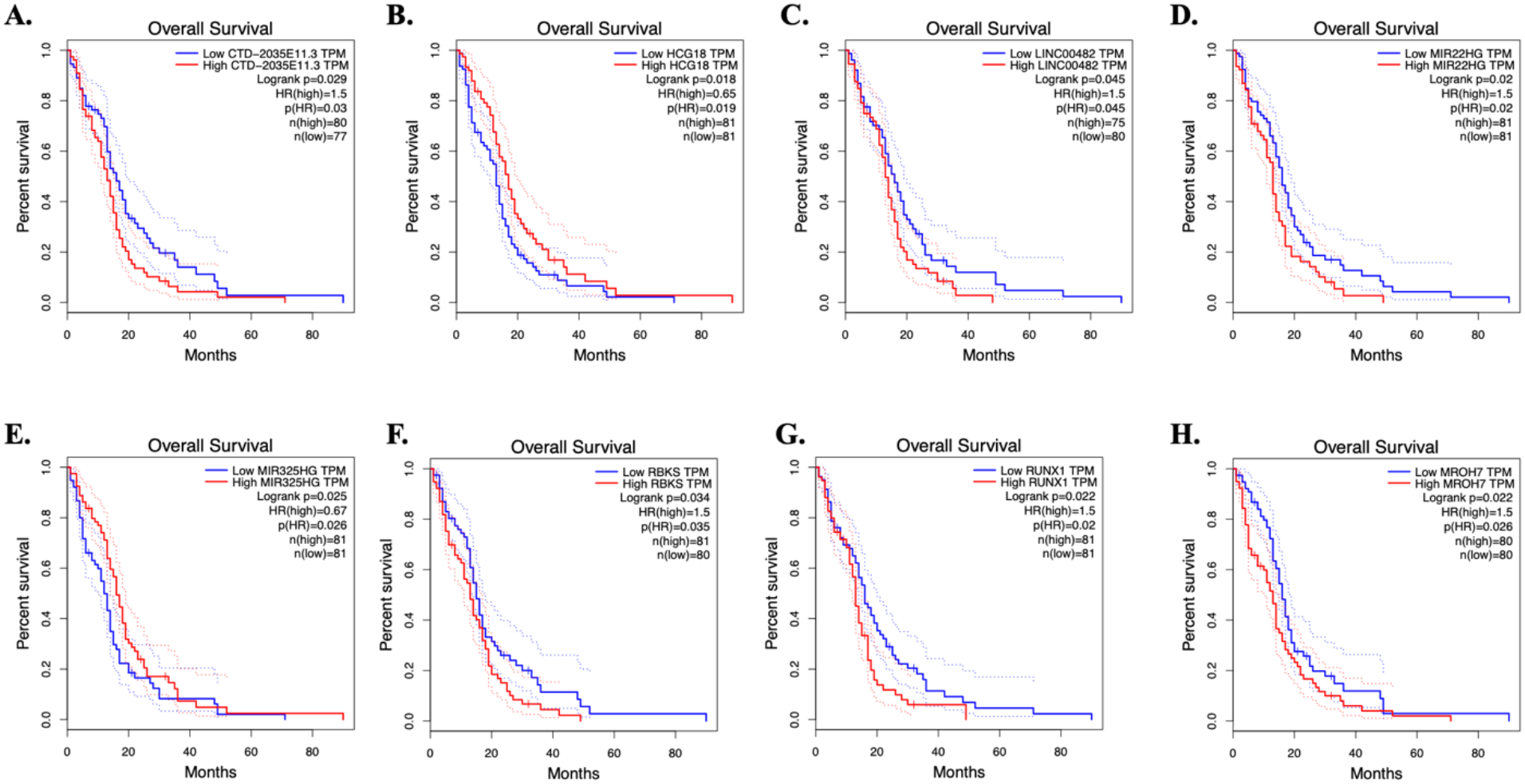
Exploratory overall survival associations of candidate lncRNAs and genomically associated genes in GBM. Kaplan–Meier overall survival curves generated using GEPIA are shown for the candidate lncRNAs (A) CTD-2035E11.3, (B) HCG18, (C) LINC00482, (D) MIR22HG, and (E) MIR335HG, and the genomically associated protein-coding genes (F) MROH7, (G) RBKS, and (H) RUNX1. TCGA-GBM patients were stratified into high- and low-expression groups according to the GEPIA survival-analysis settings. Red and blue curves indicate high- and low-expression groups, respectively. Hazard ratios and nominal log-rank p-values are reported for each analysis. Survival p-values were not adjusted for multiple testing and should therefore be interpreted as exploratory.

### scRNA-Seq reveals lnc-RNA gene expression levels in macrophages within Glioblastoma tissue

To interrogate the intra-tumoral expression of lncRNA-related genes in macrophages within glioblastoma tissue, we explored a single-cell RNA-sequencing database of glioblastoma from 28 patients, including both adult and pediatric populations.^29^ We performed an advanced gene search of 130 lncRNAs, which resulted in a gene profile demonstrating differential expression of 106 lncRNA-related genes in malignant and non-malignant cells (Figure 7). Notably, a few lncRNAs, such as BAZ2B, HLA-DRB6, BRE-AS1, MIR22HG, CALML4, and HLA-DPB2, were highly expressed in a high percentage of macrophages in glioblastoma tissue. Interestingly, all but BAZ2B showed low expression in malignant cells, oligodendrocytes, and T cells. However, among lncRNAs that were significantly expressed in the TCGA database in our analysis above, HOXA-AS2, BTN2A3P, CD99P1, MROH7-TTC4, DLGAP1-AS2, and SCAMP1-AS1 showed high expression in a moderate to low percentage of macrophages in glioblastoma tissue.

**Figure 7.**
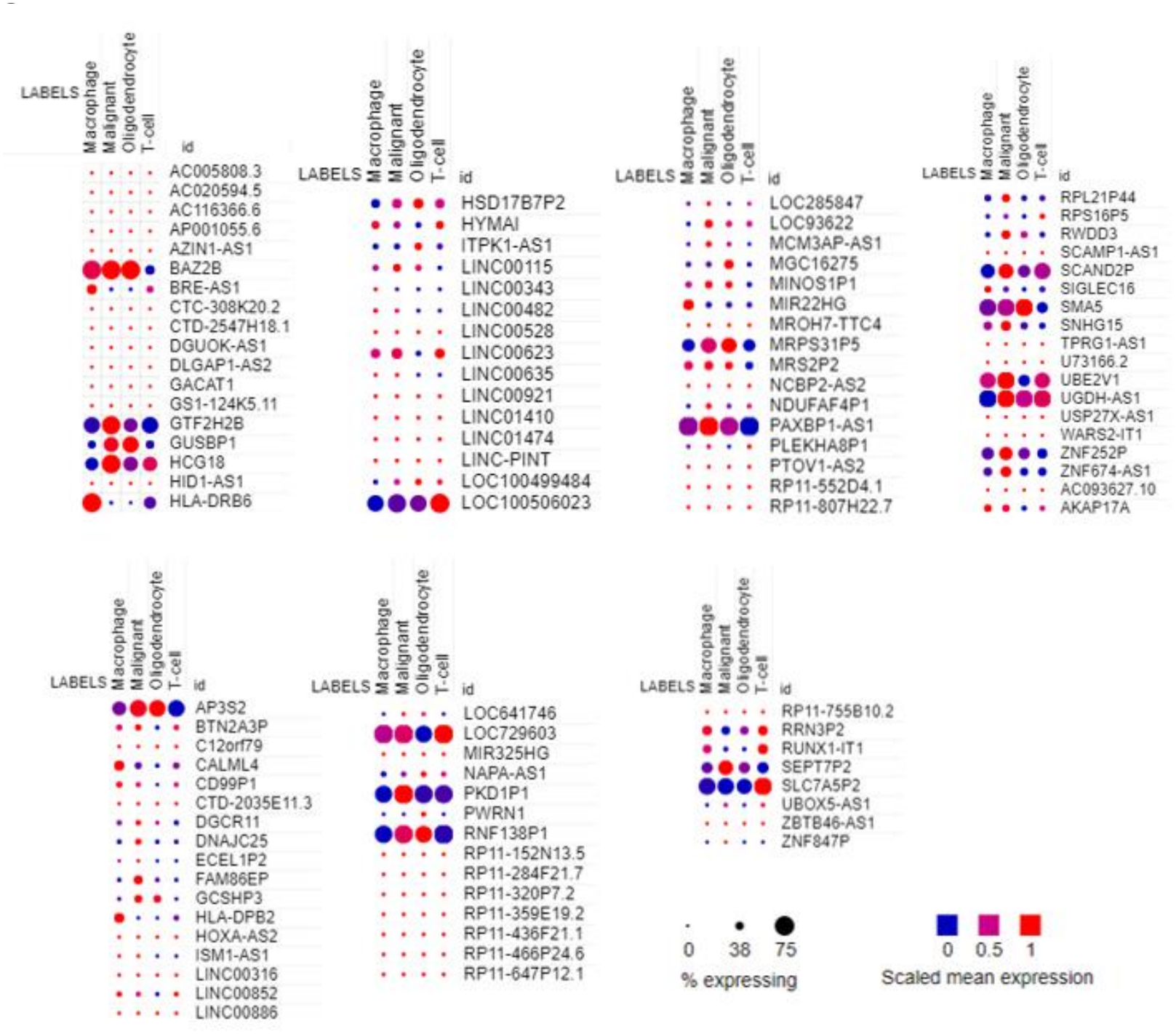
scRNA-Seq reveals lnc-RNA gene expression levels in macrophages within Glioblastoma tissue: The size of a dot represents the percentage of cells among all cells expressing lncRNA related genes in macrophages, malignant, oligodendrocyte, or T cells. The color code from blue to red indicates the relative expression level of lncRNA associated genes calculated with a Z-score.

### Functional Characterization of Protein-Coding Genes Associated with Candidate lncRNAs

The functional roles of many lncRNAs remain poorly characterized. Evaluating their genomically associated protein-coding genes may provide insight into biological processes potentially relevant to GBM progression and immune regulation. Ten associated protein-coding genes were subjected to STRING protein association network analysis^30^, followed by Gene Ontology (GO) Biological Process enrichment analysis (Table 1). The resulting networks revealed enrichment for biological processes involving intracellular trafficking, protein homeostasis, mitochondrial RNA metabolism, cellular signaling, and adhesion. Several of these processes are relevant to cellular stress responses, signaling, and intracellular transport, which may contribute to the biology of the GBM tumor microenvironment. Although these findings do not establish direct regulation by the corresponding lncRNAs, they provide functional context for the associated genomic loci and identify biological processes that may warrant further investigation.

**Table 1.** Functional enrichment of protein-coding genes genomically associated with candidate lncRNAs. Gene Ontology Biological Process enrichment was evaluated independently for RASGRP3, AZIN1, RBKS, PPFIA1, DGUOK, ZNF263, FKBP5, WDR81, BCAN, and FASTKD5 using the STRING Homo sapiens full functional-association network. MROH7 was excluded because its interaction network was predominantly supported by coexpression, and TPRG1 was excluded because only one direct interaction was identified. The documented minimum interaction score was 0.700, with up to 10 first-shell interactors per query protein. Representative nonredundant enriched terms meeting a Benjamini–Hochberg false discovery rate (FDR) < 0.05 are shown.

| **lncRNA** | **Associated Gene** | **Genomic Relationship** | **Principal Enriched Biological Process(es)** |
|---|---|---|---|
| AC020594.5 | RASGRP3 | Natural antisense | Small GTPase-mediated signal transduction; positive regulation of immune response |
| AZIN1-AS1 | AZIN1 | Intronic antisense | Polyamine biosynthetic process; regulation of polyamine transmembrane transport |
| BRE-AS1 | RBKS | Exon sense-overlapping | Pentose-phosphate shunt; purine-containing compound metabolic process |
| CTA-797E19.1 | PPFIA1 | Intron sense-overlapping | Synapse organization; protein dephosphorylation; cell adhesion |
| DGUOK-AS1 | DGUOK | Natural antisense | 2-deoxyribonucleotide metabolic process; purine deoxyribonucleotide metabolic process |
| LINC00921 | ZNF263 | Exon sense-overlapping | Regulation of DNA-templated transcription; regulation of transcription by RNA polymerase II |
| LOC285847 | FKBP5 | Exon sense-overlapping | Cellular response to heat; protein folding; nuclear receptor-mediated steroid hormone signaling |
| MIR22HG | WDR81 | Bidirectional | Early endosome-to-late endosome transport; endosomal transport; autophagy |
| RP11-284F21.7 | BCAN | Natural antisense | Cell adhesion; central nervous system development |
| UBOX5-AS1 | FASTKD5 | Intronic antisense | Mitochondrial RNA metabolic process; regulation of mitochondrial mRNA stability; mitochondrial RNA processing |

### miR22HG Knockdown Alters Gene Expression and Cell-Surface Phenotypes in Primary CD14+ Monocytes

Among the identified candidate lncRNAs, miR22HG emerged as a particularly compelling target for initial functional investigation. MIR22HG showed significant associations with cytokine and antimicrobial pathways in the ImmLnc GBM dataset and trended toward increased expression in GBM tumor compared with normal tissue. Importantly, MIR22HG is the only identified lncRNA in the ImmLnc dataset for which GEPIA survival analysis identified a nominal association between elevated MIR22HG tumor expression and poorer overall survival in GBM patients (HR = 1.5; P = 0.02)^32^. Together, these findings suggested that MIR22HG may have biological relevance to GBM-associated immune responses and warranted further investigation in primary monocytes. However, these investigations primarily examined glioma tissues or tumor cell models, leaving the role of miR22HG in primary human myeloid cells less understood. Therefore, we assessed siRNA-mediated miR22HG knockdown in primary CD14+ cells isolated from the peripheral blood of three healthy donors. Relative to control-treated cells, miR22HG expression in si-miR22HG-treated cells decreased to 0.543 ± 0.115-fold, corresponding to an approximately 45.7% reduction (Figure 8A; p < 0.05).

**Figure 8.**
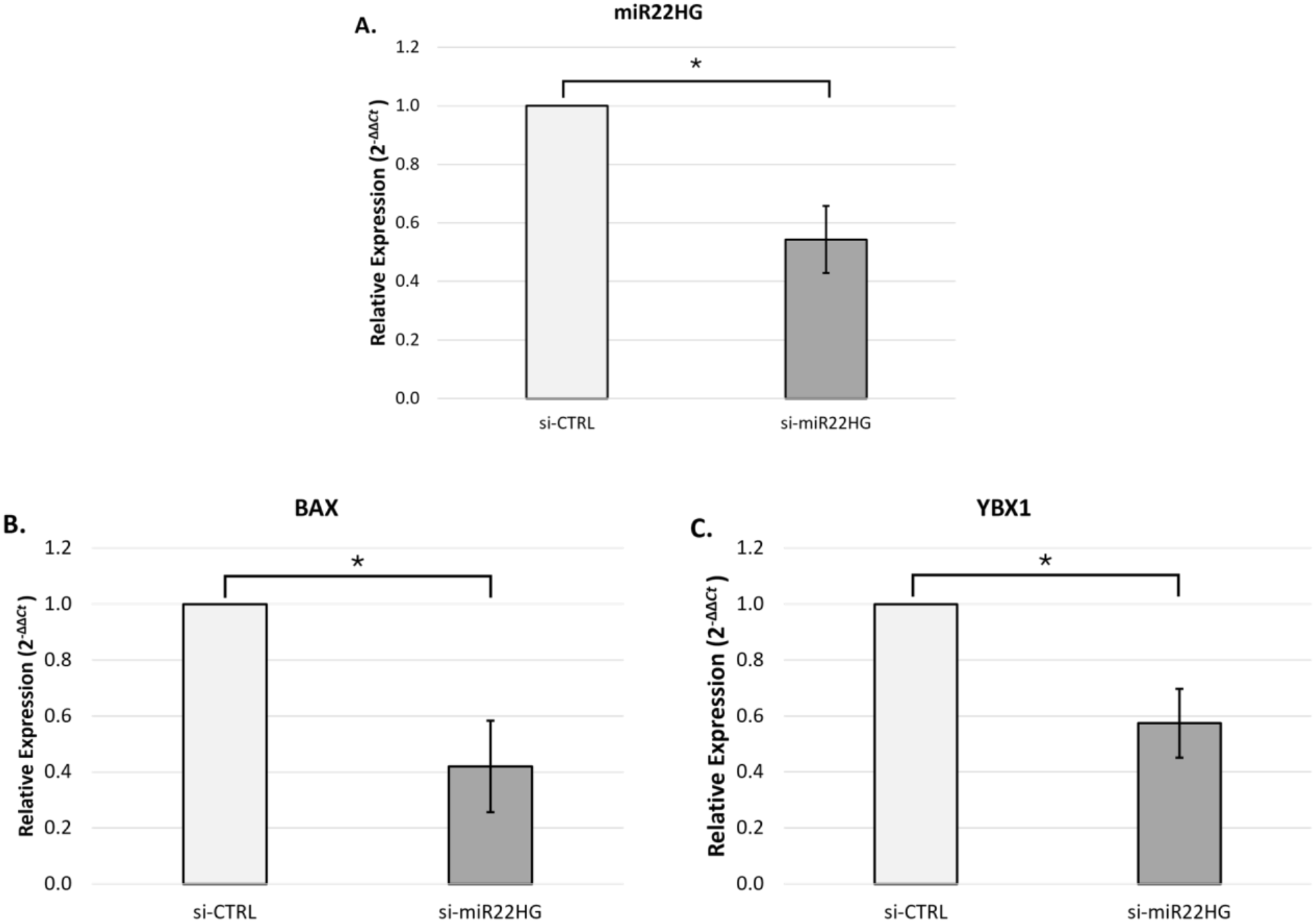
miR22HG knockdown reduces BAX and YBX1 expression in primary CD14+ cells. Relative expression of (**A**) miR22HG, (**B**) BAX, and (**C**) YBX1 following siRNA-mediated knockdown of miR22HG. Expression was normalized to RPL13A and calculated using the 2^−ΔΔCt method, with si-CTRL as the reference condition. Data are presented as mean ± SD from three healthy donors (n = 3). Statistical significance was assessed using a one-tailed paired Student’s t-test performed on ΔCt values; *P < 0.05.

LncRNAs regulate gene expression through transcriptional and post-transcriptional mechanisms; therefore, examining related protein-coding genes can provide insight into the molecular pathways associated with lncRNA activity^33^. Extensive hypoxia and regions of necrosis are hallmarks of GBM, while altered apoptotic signaling contributes to tumor survival and therapeutic resistance^34^. Given the importance of cell-death regulation in GBM, we selected BAX, a pro-apoptotic member of the BCL-2 protein family, for molecular analysis. Additionally, previous studies demonstrated that miR22HG influences BAX transcription through apoptotic signaling in a neuronal ischemia model ^35^. We therefore examined whether miR22HG knockdown altered BAX transcript expression in primary CD14+ cells. Relative to control-treated cells, BAX expression decreased to 0.42 ± 0.16-fold following miR22HG knockdown, corresponding to an approximately 58% reduction (Figure 8B; p < 0.05).

Previous single-cell transcriptomic analyses identified YBX1-expressing myeloid cell populations in GBM and revealed associations between YBX1 expression and inflammatory signaling pathways^36^. Furthermore, regulatory network analyses identified YBX1 as a predicted regulator of transcriptional programs associated with hypoxia, apoptosis, and pseudo-palisading necrosis in GBM^37,38^. Additionally, RNA–protein interaction studies have demonstrated that miR22HG directly interacts with and stabilizes YBX1 protein in lung cancer cells^37^. Although this interaction has not been established in GBM, these findings suggest that YBX1 may be responsive to miR22HG-associated regulatory mechanisms and support investigating this relationship in a myeloid cell context. These observations motivated our examination of YBX1 transcript expression following miR22HG knockdown in primary CD14+ cells. Relative to control-treated cells, YBX1 expression decreased to 0.57 ± 0.12-fold following miR22HG knockdown, representing an approximately 43% reduction (Figure 8C; p < 0.05). Collectively, these findings demonstrate that siRNA-mediated miR22HG knockdown was accompanied by significant reductions in BAX and YBX1 transcript expression in primary CD14+ cells.

Given the identification of miR22HG in GBM associated myeloid populations, we next investigated whether miR22HG knockdown was accompanied by changes in myeloid cell-surface markers. Macrophages contribute to the GBM immune microenvironment and are enriched in hypoxic and necrotic tumor regions, where local conditions influence their activation states^39,40^. Previous studies have also implicated miR22HG in the regulation of inflammatory signaling, with evidence suggesting that its effects vary across cellular and physiological contexts^41,42^. To investigate potential changes in myeloid phenotypes following miR22HG knockdown, we examined CD80 and CD86, commonly associated with pro-inflammatory states, and CD206 and CD163, commonly associated with immunoregulatory states^39^.

RT-qPCR analysis revealed no statistically significant changes in CD80, CD86, or CD206 transcript expression following miR22HG knockdown. In contrast, CD163 transcript expression increased significantly to 1.46 ± 0.42-fold relative to control-treated cells (p = 0.046; Supplemental Figure S2). To further characterize myeloid cell-surface phenotypes, we performed flow cytometry to distinguish single-positive and double-positive CD80/CD86- and CD206/CD163-defined populations among live CD14+ cells following miR22HG knockdown. No statistically significant changes were observed in CD80/CD86-defined populations following miR22HG knockdown. Although CD206 transcript expression did not change significantly, flow cytometry revealed a significant increase in the proportion of CD206+CD163− cells (mean Δ = +7.37 percentage points, p = 0.027), accompanied by a significant decrease in the proportion of CD206+CD163+ cells (mean Δ = −8.90 percentage points, p = 0.026; Supplemental Figure S3). Collectively, these findings indicate that miR22HG knockdown was associated with selective changes in CD163 transcript expression and altered proportions of CD206/CD163-defined myeloid cell populations, rather than a uniform shift across the phenotypic markers examined.

To further investigate whether miR22HG knockdown altered the release of myeloid-associated soluble factors, conditioned media were collected 24 hours after electroporation, and CCL18 and soluble CD206 (MMR) concentrations were measured by ELISA. CCL18 concentrations did not differ significantly between control-treated and si-miR22HG-treated cells (p = 0.485). In contrast, soluble CD206 concentrations were numerically higher following miR22HG knockdown, increasing from 0.45 ± 0.10 ng/mL in control-treated cells to 0.69 ± 0.22 ng/mL in si-miR22HG-treated cells, although this difference did not reach statistical significance (p = 0.152; Supplemental Figure S4). Thus, the transcriptional and cell-surface phenotypic changes observed following miR22HG knockdown were not accompanied by statistically significant differences in CCL18 or soluble CD206 concentrations under the conditions examined.

## DISCUSSION

Immunotherapy has produced substantial clinical benefits in several malignancies; however, comparable clinical improvements have not been achieved in GBM. Randomized phase III trials evaluating the programmed cell death protein 1 (PD-1) inhibitor nivolumab in recurrent and newly diagnosed GBM failed to demonstrate improvements in overall survival compared with established approaches^7–9^. These clinical failures highlight the need to better understand the molecular mechanisms underlying immune dysfunction in GBM. The GBM tumor microenvironment contains abundant tumor-associated myeloid cells, including resident microglia and infiltrating monocyte-derived macrophages, which exhibit considerable transcriptional and functional heterogeneity influenced by local microenvironmental conditions^43^. Increasing evidence indicates that the interactions between malignant cells and the immune microenvironment are shaped by both tumor-intrinsic genetic alterations and changes in cellular signaling. Genomic and single-cell analyses of GBM have identified recurrent alterations in EGFR, PDGFRA, CDK4, NF1, and other genes associated with growth factor signaling and cellular regulation, which regulate malignant transcriptional cell states^29,44^. These findings suggest that GBM-associated immune dysfunction occurs within a genetically and transcriptionally heterogeneous environment.

LncRNAs participate in transcriptional, post-transcriptional, and epigenetic regulation and may contribute to tumor progression and altered immune responses^17–25^. We therefore profiled lncRNAs in peripheral CD14+ monocytes from patients with GBM and healthy donors. Following annotation-based filtering, 124 nonredundant lncRNA probe records were retained. Cross-referencing with ImmLnc identified 11 unique candidates associated with immune pathways in GBM, including antigen processing and presentation, cytokine and chemokine signaling, antimicrobial responses, and natural killer cell cytotoxicity. Four of these lncRNAs – LINC00152, LINC00623, RP11-552D4.1 (LINC01736), and SCAMP1-AS1 – exhibited higher expression in GBM tissue, together with four genomically associated protein-coding genes: PPFIA1, FKBP5, WDR81, and FASTKD5. These findings align with growing recognition that lncRNAs contribute to the molecular heterogeneity of GBM ^45^. Through an integrative analysis of TCGA and GTEx transcriptomic datasets, Rana and Grans implicated CYTOR (LINC00152) in predicted regulatory relationships involving YBX1, TGFBR1, and CD44, linking this transcript to molecular pathways associated with tumor growth and cellular signaling. ^45^

To incorporate clinical relevance into candidate prioritization, we evaluated associations between lncRNA expression and overall survival in TCGA-GBM. Among the candidates examined, miR22HG demonstrated a nominal association between elevated tumor expression and poorer overall survival. Although elevated miR22HG expression was nominally associated with poorer overall survival (HR = 1.5; P = 0.02), this finding should be interpreted as exploratory because multiple candidate lncRNAs were evaluated without adjustment for multiple comparisons. Previous studies have implicated miR22HG in GBM proliferation, invasion, and Wnt/β-catenin signaling^32^. However, the survival association observed in our analysis was not significant after accounting for multiple testing. The absence of significant survival associations for the remaining candidates also suggests that their potential relevance to GBM may extend beyond conventional prognostic relationships, particularly given their identification through immune-pathway associations rather than tumor survival signatures.

Further insight into the cellular relevance of these candidates was obtained through single-cell transcriptomic analyses of glioma tissue. Several identified lncRNAs and associated protein-coding genes were detectable within macrophage-annotated populations, supporting their investigation in the context of GBM-associated myeloid biology. Recent multi-omics studies have substantially expanded our understanding of these cellular populations. Miller et al. (2025) integrated single-cell transcriptomic, chromatin accessibility, spatial transcriptomic, and functional analyses across 85 gliomas to identify four major immunomodulatory myeloid programs: systemic inflammatory, microglial inflammatory, complement immunosuppressive, and scavenger immunosuppressive^46^. These programs were shared across myeloid populations and were influenced by hypoxia, inflammatory cytokines, TGF-β, and glucocorticoid signaling^46^. Importantly, their analyses of matched peripheral blood and tumor samples identified related monocyte transcriptional programs and demonstrated that peripheral monocytes could acquire glioma-associated myeloid phenotypes following infiltration into patient-derived glioma organoids.

These findings provide a compelling molecular framework for investigating whether lncRNAs identified in circulating CD14+ monocytes participate in the transcriptional programs characterizing GBM-associated myeloid populations. Multimodal single-cell profiling of peripheral blood immune populations from treatment-naive GBM patients identified heterogeneous classical monocyte subsets exhibiting altered antigen-presentation, inflammatory, and metabolic programs^47^. Their analyses revealed reduced MHC class II-associated expression and increased immunoregulatory mediators, including IL1R2 and CD163, together with transcriptional similarities between selected circulating monocyte populations and tumor-associated macrophages. Complementary mechanistic evidence has demonstrated that GBM-derived GM-CSF suppresses type I interferon-stimulated gene expression in primary human monocytes through TGF-β-associated signaling^48^. Together, these studies highlight the importance of transcriptional regulation in establishing distinct GBM-associated myeloid states and provide additional biological relevance to our identification of lncRNAs associated with cytokine signaling, antigen processing and presentation, and other immune-related pathways.

The potential functional significance of the identified lncRNAs was further explored through enrichment analysis of their genomically associated protein-coding genes. STRING networks centered on PPFIA1 and FKBP5 were enriched for processes involving cellular adhesion and receptor signaling, and protein folding and stress responses, respectively. Networks associated with WDR81 and SCAMP1 were enriched for endosomal trafficking, autophagy, exocytosis, and vesicle-mediated transport, whereas UBOX5 and FASTKD5 networks implicated protein quality control and mitochondrial RNA metabolism. These findings are particularly relevant to recent molecular studies demonstrating that intracellular trafficking, metabolic regulation, and cellular stress responses contribute to GBM-associated myeloid phenotypes. Miller et al. (2025) identified immunomodulatory myeloid programs associated with hypoxia, inflammatory signaling, and unfolded protein responses^46^. Similarly, research has shown endoplasmic reticulum stress-associated PERK–ATF4 signaling promotes metabolic reprogramming and histone lactylation in GBM-associated monocyte-derived macrophages, contributing to immunosuppressive activity^49^. Regarding trafficking-associated processes, tumor-associated macrophages internalize and recycle myelin-derived lipids, supporting GBM progression through metabolic interactions with malignant cells^50^. Additionally, increased mitochondrial activity and extracellular ATP production in GBM-associated microglia promoted glioma proliferation and invasion through P2X7R signaling^51^. Together, these studies establish the relevance of several biological processes represented in our STRING networks to GBM-associated myeloid biology. Although these published mechanisms provide functional context, they do not establish that PPFIA1, FKBP5, WDR81, SCAMP1, UBOX5, FASTKD5, or their associated lncRNAs directly mediate these processes in GBM myeloid cells.

Recent studies have provided direct evidence that lncRNA-associated pathways can influence the GBM immune microenvironment. Glioblastoma stem cell-derived exosomal NEAT1 promotes the development of SIRPA-expressing macrophages through an HSP90B1/STAT3-dependent mechanism, impairing macrophage phagocytic activity and promoting tumor progression^52^. Although these mechanisms involve lncRNAs not identified among our prioritized candidates, they demonstrate how lncRNA-associated signaling can influence interactions between GBM cells and the myeloid compartment. Similarly, distinct lncRNA signatures were associated with inflammatory and immunosuppressive immune environments in experimental high-grade glioma models, with additional single-cell and spatial analyses supporting context-dependent expression within glioma-associated immune populations^53^. These findings reinforce the potential relevance of investigating immune-associated lncRNAs as components of the molecular networks underlying myeloid heterogeneity in GBM.

Together, our analyses identified a group of immune-associated lncRNAs potentially relevant to the molecular and cellular characteristics of GBM. Integrating peripheral monocyte expression profiling with immune-pathway associations, tumor transcriptomics, clinical outcomes, single-cell expression, and functional enrichment provided a framework for prioritizing candidates for further investigation. Among these, miR22HG was selected for initial functional studies based on its immune-pathway associations, detectable expression in intratumoral macrophages, and exploratory association with overall survival.

We therefore investigated whether miR22HG depletion influenced molecular and phenotypic characteristics of primary human CD14+ monocytes. miR22HG knockdown produced selective, rather than global, changes in the measured molecular and myeloid-cell phenotypic markers, reducing BAX and YBX1 transcript expression, increasing CD163 transcript expression, and altering the proportions of CD206+CD163− and CD206+CD163+ cell populations. These findings suggest that miR22HG depletion is associated with changes in selected myeloid regulatory processes rather than inducing a uniform macrophage activation state. This is consistent with current single-cell models of GBM that describe tumor-associated myeloid cells as heterogeneous and plastic rather than discrete M1- or M2-like populations^39,43,46^. Previous studies have also implicated miR22HG in inflammatory signaling through context-dependent mechanisms. In hypoxia-exposed cardiomyocytes, miR22HG enhanced NF-κB activation, whereas miR22HG overexpression reduced inflammatory cytokine production in renal ischemia/reperfusion injury models^41,42^. Although these findings were obtained outside the myeloid compartment, they suggest that the inflammatory consequences of miR22HG activity may depend on cellular context and upstream signaling conditions.

The reduction in BAX transcript expression may affect myeloid cell survival, since BAX is a pro-apoptotic BCL-2 family protein. BAX promotes mitochondrial outer membrane permeabilization, cytochrome c release, and downstream caspase activation during intrinsic apoptosis^54^. Direct BAX silencing has been shown to reduce experimentally induced cell death in primary human macrophages^55^. In GBM, BAX regulation has been investigated primarily in the malignant compartment rather than in tumor-associated myeloid cells. GBM Recurrence is associated with a shift toward an anti-apoptotic BCL-2 family profile, characterized by increased anti-apoptotic protein expression and decreased BAX expression^56^. Furthermore, expression of Baxψ, a pro-apoptotic BAX variant, was associated with prolonged survival in patients with GBM^57^. Together, these studies highlight the importance of BAX-associated apoptotic regulation in GBM progression and clinical outcomes, although its role in GBM-associated myeloid cells remains less understood.

miR22HG knockdown also reduced YBX1 transcript expression, suggesting that a previously described miR22HG-YBX1 regulatory relationship may extend to primary human myeloid cells. In lung cancer tissue, miR22HG stabilizes YBX1 protein, while its depletion reduces YBX1 protein abundance without significantly altering mRNA expression^58^. In contrast, our observed reduction in YBX1 transcript expression suggests that additional or context-dependent regulatory mechanisms may operate in primary CD14+ cells. YBX1 has also been implicated in macrophage phagocytosis and inflammatory responses, while single-cell analyses have associated YBX1 with myeloid inflammatory signaling in GBM^36,59^. In malignant GBM cells, YBX1 promotes tumor growth through CCT4 translational regulation and downstream mLST8/mTOR signaling^60^. Together, these findings suggest that YBX1 may have distinct roles across malignant and myeloid compartments. However, whether miR22HG-associated reductions in YBX1 transcript expression influence myeloid immune function remains unknown.

The relationship between miR22HG and downstream regulatory targets may also involve its function as the host transcript for miR-22-3p and miR-22-5p. Studies have shown that miR22HG depletion in GBM cells reduced the abundance of these mature microRNAs, altered downstream targets including SFRP2 and PCDH15, and suppressed Wnt/β-catenin signaling^32^. These findings indicate that the effects of miR22HG depletion may arise from changes in the host transcript, its processed microRNAs, or both. Because mature miR-22 expression was not assessed in the present study, the relative contributions of these mechanisms to the observed changes in BAX, YBX1, and myeloid phenotypic markers cannot yet be distinguished.

Lastly, miR22HG knockdown was associated with changes in CD206/CD163-defined myeloid phenotypes. CD163 transcript expression increased, whereas flow cytometry showed an increase in CD206+CD163− cells and a decrease in CD206+CD163+ cells. These observations may reflect the distinction between bulk transcript abundance and the frequencies of cell-surface-marker-defined populations measured by RT-qPCR and flow cytometry, respectively. Although CD163 and CD206 are commonly associated with immunoregulatory macrophage states, neither marker independently defines macrophage polarization^61^. Furthermore, studies in GBM have associated CD163 expression with aggressive glioma features while revealing distinct spatial distributions and survival associations for CD163+ and CD206+ macrophage populations^38,59^. Together, these findings suggest that miR22HG knockdown is associated with changes in selected myeloid surface-marker-defined populations, rather than inducing a uniform pro-inflammatory or anti-inflammatory activation state. Despite the observed transcriptional and cell-surface changes, miR22HG knockdown did not significantly alter CCL18 or soluble CD206 concentrations in conditioned media.

## CONCLUSION

In conclusion, this study used pilot lncRNA array data from peripheral CD14+ myeloid cells of patients with GBM and healthy donors to retain 124 nonredundant lncRNA probe records and identify 11 immune-pathway-associated candidate lncRNAs and subsequently applied complementary bioinformatic approaches to prioritize candidates with potential immune and clinical relevance. miR22HG emerged as a particularly compelling candidate based on its association with immune-related pathways, patient survival, and expression in GBM-associated macrophages. Experimental evaluation in primary CD14+ cells from healthy donors demonstrated that miR22HG knockdown was associated with reduced BAX and YBX1 transcript expression, increased CD163 transcript expression, and altered proportions of CD206+CD163− and CD206+CD163+ cell populations. These observations suggest that miR22HG may contribute to selected molecular and phenotypic characteristics of human myeloid cells, although its effects on immune function and therapeutic response remain uncharacterized.

Although these findings were generated from a small cohort, they provide a rationale for further investigating miR22HG and other prioritized lncRNAs in GBM-associated myeloid cells. Several limitations warrant consideration, including the small donor cohort, the use of healthy-donor myeloid cells for knockdown experiments, and the exploratory statistical analyses across multiple endpoints. In addition, changes in BAX and YBX1 were assessed at the transcript level but were not linked to functional outcomes such as apoptosis, phagocytosis, or antigen presentation. Future studies should validate these findings in larger cohorts and compare the effects of miR22HG knockdown in peripheral and GBM-associated myeloid cells, including under hypoxic conditions and in tumor–myeloid co-culture models. Protein-level validation and functional assays will further clarify the mechanisms underlying these effects and determine whether miR22HG and other prioritized lncRNAs represent potential targets for modifying myeloid immune responses and improving immunotherapeutic strategies in GBM.

## SUPPLEMENTAL MATERIALS

Supplemental Figure S1: Quality Control of Microarray Probes, Supplemental Figure S2: Myeloid cell-surface marker transcript expression following miR22HG knockdown, Supplemental Figure S3: Changes in CD14+ myeloid cell-surface phenotypes following miR22HG knockdown, Supplemental Figure S4: Soluble CCL18 and CD206 concentrations following miR22HG knockdown, Supplemental Table S1: Materials and Reagents, Supplemental Table S2: Significant lncRNA – Immune-related pathway associations in GBM, Supplemental Table S3: Genomic relationships between candidate lncRNAs and associated protein-coding genes, Supplemental Table S4: GEPIA overall survival results for candidate lncRNAs and their associated coding-genes.

## ACKNOWLEDGEMENTS

This research was supported by the NINDS Intramural Research Program at the National Institutes of Health. Research reported in this publication was supported in part by the Pediatrics/Winship Flow Cytometry Core of Winship Cancer Institute of Emory University (RRID: SCR_022324), Children’s Healthcare of Atlanta and NIH/NCI under award number P30CA138292. The content is solely the responsibility of the authors and does not necessarily represent the official views of the National Institutes of Health.

## AUTHOR CONTRIBUTION

Conceptualization: E.N; Methodology: J.GH, E.WR. A.N, V.S, G.D, H.S, J.L, K.J, O.A; Software: K.J, A.N, V.S, G.D, H.S, J.L, O.A; Validation: J.GH, E.WR. V.S, G.D, H.S; Formal Analysis: J.GH, E.WR. A.N, V.S, G.D, H.S, J.L, K.J, O.A; Investigation: A.N, V.S, G.D, H.S, J.L, K.J, O.A.; Resources: E.N; Writing – Original Draft Preparation: J.GH, E.WR. A.N, V.S, G.D, H.S, J.L, K.J, O.A.; Writing – Review & Editing: E.N Visualization: E.N; Supervision E.N; Project Administration: E.N; Funding Acquisition: E.N.

