## Supplemental Figures for "Immune-related lncRNAs in Glioblastoma Patient Myeloid Cells"

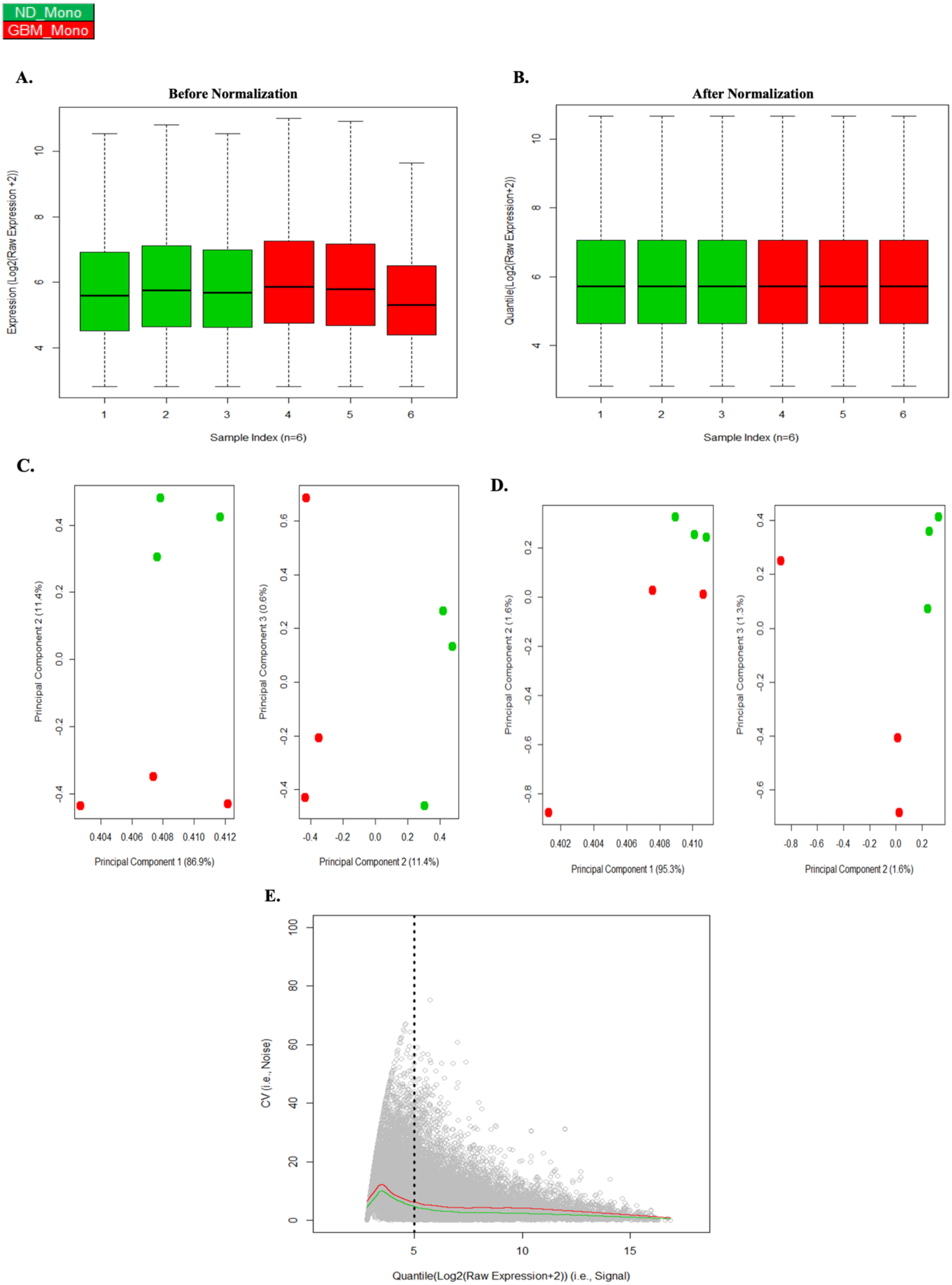

**Supplemental Figure S1. Quality Control of Microarray Probes.** Expression distributions of lncRNA probes in healthy-donor (green; $n = 3$) and GBM (red; $n = 3$) CD14+ monocyte samples (A) before and (B) after quantile normalization. Covariance-based principal component analysis (C) before and (D) after signal-dependent noise filtering; axis labels indicate the proportion of variation represented by each component. (E) Coefficient-of-variation noise model plotted against expression, with the vertical dashed line marking the selected cutoff of 5.

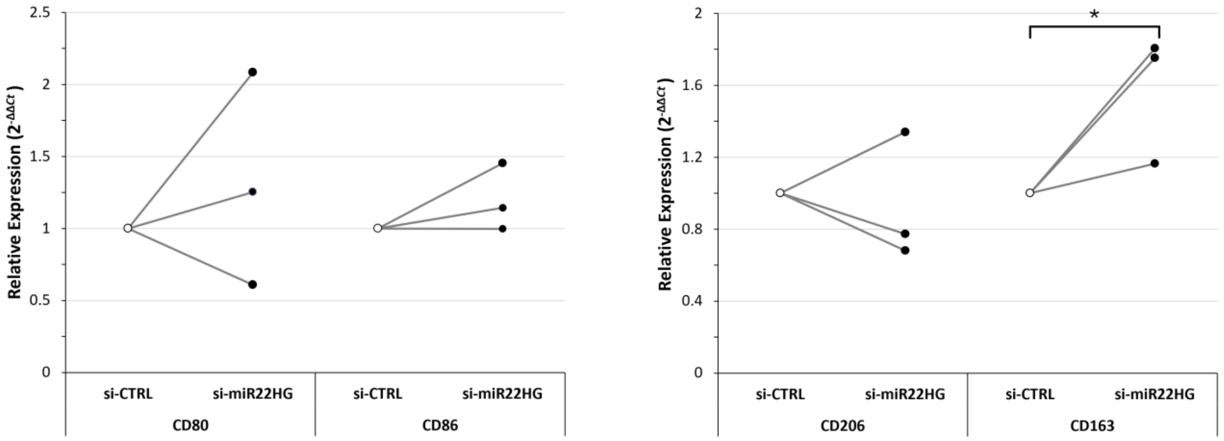


**Supplemental Figure S2. Myeloid cell-surface marker transcript expression following miR22HG knockdown.** Relative expression of CD80, CD86, CD206, and CD163 following siRNA-mediated knockdown of miR22HG in primary CD14+ cells isolated from three healthy donors. Gene expression was normalized to RPL13A and calculated using the 2-ΔΔCt method, with si-CTRL as the reference condition. Lines connect paired measurements from the same donor ($n = 3$). Statistical significance was assessed separately for each gene using one-tailed paired Student’s t-test performed on ΔCt values, *$p < 0.05$.

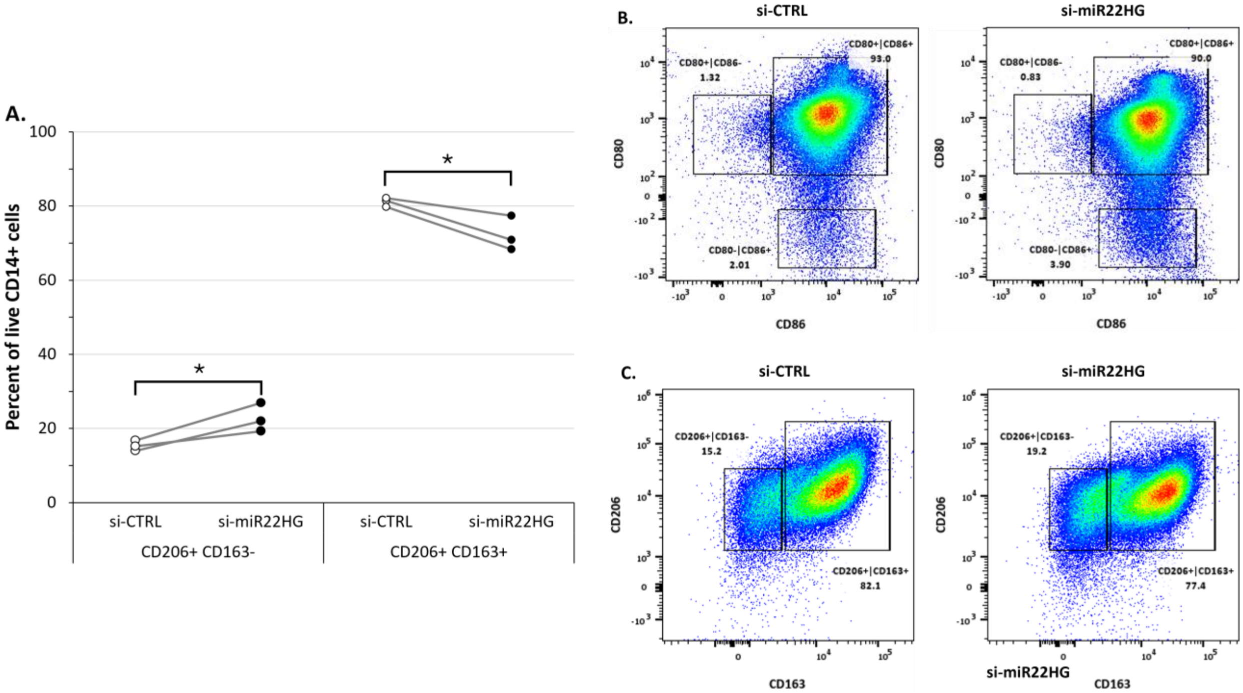


**Supplemental Figure S3. Changes in CD14+ myeloid cell-surface phenotypes following miR22HG knockdown.** (**A**) Quantification of CD206+CD163- and CD206-CD163+ populations among live CD14+ cells across independent donors. Lines connect paired measurements from the same donor ($n = 3$). Statistical significance was using one-tailed paired Student’s t-test on donor-level percentages, *$p < 0.05$. (**B**) Representative flow cytometry plots showing CD80/CD86, and (**C**) CD206/CD163 expression following siRNA electroporation.

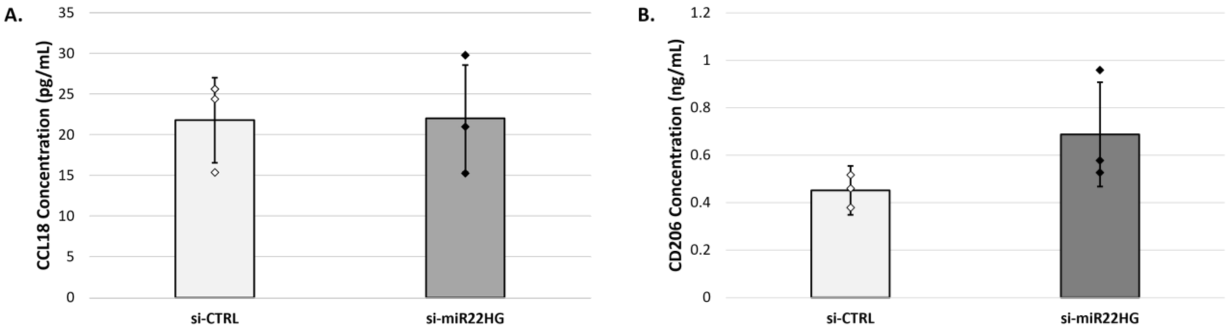


**Supplemental Figure S4. Soluble CCL18 and CD206 concentrations following miR22HG knockdown.** (**A**) CCL18 and (**B**) soluble CD206 (MMR) concentrations in cell culture supernatants following siRNA electroporation. Error bars represent ±SD and points represent individual donors.

### Supplemental Tables

Electroporation

| Product | Specifications | | Vender/Catalog Number |
| --- | --- | --- | --- |
| Custom miR22HG DsiRNA | Forward (5’ to 3’) | CAGGAAAUUCAUAAAAGAAU | IDTDNA |
| | Reverse (3’ to 5’) | GUGUCCUUUAAGUAUUUUCUU | |
| Negative Control DsiRNA, 5 nmol | | | IDTDNA (#51011404) |

Flow Cytometry Antibody Panel and Reagents

| Antigen | Fluorochrome | Host Species/Isotype | Vender/Catalog Number |
| --- | --- | --- | --- |
| Live-Dead | Zombie NIR Fixable Viability Kit | | BioLegend (423105) |
| CD14 | BUV395 | Mouse Anti-Human | BD Horizon (563561) |
| CD80 | BV605 | Mouse Anti-Human | BD Horizon (563315) |
| CD86 | FITC | Mouse Anti-Human | BD Pharmingen (555657) |
| CD206 | PE/Cyanine-7 | Mouse Anti-Human | BioLegend (321124) |
| CD163 | BV711 | Mouse Anti-Human | BD Horizon (563889) |

RT-qPCR Primer Sequences

| Gene Target | Primer direction | Primer sequence |
| --- | --- | --- |
| RPL13A | FWD | CAT AGG AAG CTG GGA GCA AG |
| | REV | GCC CTC CAA TCA GTC TTC TG |
| miR22HG | FWD | GGG CAA AGG CTC TCC AAC TT |
| | REV | CGA ACA GCA GGG TGG ATG AT |
| YBX1 | FWD | TAG ACG CTA TCC ACG TCG TAG |
| | REV | ATC CCT CGT TCT TTT CCC CAC |
| BAX | FWD | CCC GAG AGG TCT TTT TCC GAG |
| | REV | CCA GCC CAT GAT GGT TCT GAT |
| CD80 | FWD | ATC ACC ATC CAA GTG TCC ATA CCT C |
| | REV | AGA AAC ATT GTG ACC ACA GGA CAG |
| CD86 | FWD | TTG ATA ATG GGA TGA ATG GAA GGA |
| | REV | CGT AGG ACA TCT AGG CTA AG |
| CD206 | FWD | TCG GGT TTA TGG AGC AGG TG |
| | REV | TTT CTT GTC TGT TGC CGT AGT T |
| CD163 | FWD | TTT GTC AAC TTG AGT CCC TTC AC |
| | REV | TCC CGC TAC ACT TGT TTT CAC |

**Supplemental Table S1:** Materials

| lncRNA ID | lncRNA Symbol | Immune Pathway | Adjusted p-value | ES |
| --- | --- | --- | --- | --- |
| ENSG00000254484 | CTA-797E19.1 | Chemokine Receptors | 0.007 | 0.685 |
| | | Cytokines | 0.007 | 0.429 |
| | | Cytokine Receptors | 0.007 | 0.427 |
| ENSG00000222041 | LINC00152 | Antigen Processing/Presentation | 0.012 | 0.553 |
| | | Antimicrobials | 0.012 | 0.423 |
| ENSG00000226067 | LINC00623 | Antigen Processing/Presentation | 0.017 | 0.497 |
| | | Antimicrobials | 0.017 | 0.410 |
| ENSG00000231177 | LINC00852 | Antigen Processing/Presentation | 0.018 | -0.533 |
| | | Cytokine Receptors | 0.018 | 0.458 |
| ENSG00000225331 | AP001055.6 | Cytokines | 0.025 | 0.410 |
| ENSG00000228058 | RP11-552D4.1 | Antimicrobials | 0.023 | 0.428 |
| ENSG00000186594 | MIR22HG | Antimicrobials | 0.009 | 0.437 |
| | | Cytokines | 0.009 | 0.488 |
| ENSG00000229953 | RP11-284F21.7 | Antigen Processing/Presentation | 0.012 | -0.500 |
| | | Chemokine Receptors | 0.012 | 0.650 |
| | | Cytokine Receptors | 0.012 | 0.428 |
| ENSG00000257139 | RP11-320P7.2 | Antigen Processing/Presentation | 0.007 | 0.502 |
| | | Antimicrobials | 0.007 | 0.386 |
| | | Natural Killer Cell Cytotoxicity | 0.007 | 0.511 |
| ENSG00000245556 | SCAMP1-AS1 | Antigen Processing/Presentation | 0.020 | 0.556 |
| ENSG00000235958 | UBOX5-AS1 | Cytokine Receptors | 0.021 | 0.457 |

**Supplementary Table S2. Significant lncRNA – Immune-related pathway associations in GBM.** Twenty-one significant associations between 11 candidate lncRNAs and 6 immune-related pathways significantly associated with GBM using the ImmLnc database. Positive and negative ES values describe the direction of pathway enrichment in the ImmLnc ranked-gene analysis, not differential expression in peripheral-blood monocytes. Adjusted p-values are rounded for display.

| Associated Gene ID | Associated Gene Symbol | lncRNA Gene Symbol | Relationship to Associated Gene |
| --- | --- | --- | --- |
| ENSG00000288198 | PPFIA1 | CTA-797E19.1 | intron sense-overlapping[1] |
| ENSG00000096060 | FKBP5 | LINC00152 | exon sense-overlapping[2] |
| ENSG00000276021 | WDR81 | MIR22HG | bidirectional[3] |
| ENSG00000085365 | SCAMP1 | SCAMP1-AS1 | natural antisense[4] |
| ENSG00000185019 | UBOX5 | UBOX5-AS1 | natural antisense[4] |
| ENSG00000215251 | FASTKD5 | UBOX5-AS1 | intronic antisense[5] |

**Supplementary Table S3. Genomic relationships between candidate lncRNAs and associated protein-coding genes.** Associated protein-coding genes and their genomic relationships to candidate lncRNAs were identified using Arraystar microarray annotation data. Genomic relationships were classified as follows: [1]**Intron sense-overlapping**, the lncRNA overlaps an intron of a protein-coding transcript on the same strand; [2]**Exon sense-overlapping**, an exon of the lncRNA overlaps an exon of a protein-coding transcript on the same strand; [3]**Bidirectional**, the lncRNA and protein-coding transcript are oriented head-to-head on opposite strands; [4]**Natural antisense**, the lncRNA overlaps a protein-coding transcript on the opposite strand; and [5]**Intronic antisense**, the lncRNA overlaps an intron of a protein-coding transcript on the opposite strand. These relationships represent genomic annotations and do not establish direct regulatory interactions.

**A.**

| lncRNA ID | lncRNA Symbol | HR value | p-value |
| --- | --- | --- | --- |
| ENSG00000254484 | CTA-797E19.1 | NA | NA |
| ENSG00000222041 | LINC00152 | 1.3 | 0.19 |
| ENSG00000226067 | LINC00623 | 1.1 | 0.58 |
| ENSG00000231177 | LINC00852 | 1.3 | 0.13 |
| ENSG00000225331 | AP001055.6 | 1.4 | 0.06 |
| ENSG00000228058 | RP11-552D4.1 | 0.96 | 0.81 |
| ENSG00000186594 | MIR22HG | 1.5 | 0.02 |
| ENSG00000229953 | RP11-284F21.7 | 0.9 | 0.57 |
| ENSG00000257139 | RP11-320P7.2 | 1.1 | 0.47 |
| ENSG00000245556 | SCAMP1-AS1 | 1.1 | 0.74 |
| ENSG00000235958 | UBOX5-AS1 | 0.85 | 0.4 |

**B.**

| Gene ID | Gene Symbol | Associated lncRNA | HR value | p-value |
| --- | --- | --- | --- | --- |
| ENSG00000288198 | PPFIA1 | CTA-797E19.1 | 0.84 | 0.34 |
| ENSG00000096060 | FKBP5 | LINC00152 | 1 | 0.84 |
| ENSG00000276021 | WDR81 | MIR22HG | 1 | 0.94 |
| ENSG00000085365 | SCAMP1 | SCAMP1-AS1 | 0.88 | 0.47 |
| ENSG00000185019 | UBOX5 | UBOX5-AS1 | 1.1 | 0.68 |
| ENSG00000215251 | FASTKD5 | UBOX5-AS1 | 0.82 | 0.26 |

**Supplementary Table S4. GEPIA overall survival results for candidate lncRNAs and their associated coding-genes.** Hazard ratios (HRs) and nominal survival p-values for 11 candidate lncRNAs and six genomically associated coding genes analyzed using TCGA-GBM data in GEPIA. Results compare expression-defined patient groups. NA denotes an unavailable survival result at the selected grouping thresholds, not a nonsignificant association. p-values are unadjusted for multiple testing.
